# Development of a High-throughput Fluorescence-based Assay for Protein Kinase C

**DOI:** 10.64898/2026.11.30.770384

**Authors:** Samuel R. Wyatt, Thomas F. Randall, Lucy Rai Thulung, Samantha G. Anderson, Matthew P. Goetz, Matthew J. Schellenberg

## Abstract

Protein kinase C (PKC) isozymes are regulated by second messenger signals such as Ca^2+^ and lipid cofactors, creating a need for biochemical assays that are suitable for measuring PKC activity in a defined and customizable assay. Here we repurpose the genetically encoded ExRai-CKAR reporter, previously used to report PKC activity in living cells, as a purified, real-time, plate-based PKC activity assay. Phosphorylation of ExRai-CKAR couples engagement of its FHA1 domain to changes in its circularly permuted GFP, producing a change in the 480/405 nm excitation ratio measured at 530 nm emission. Recombinant ExRai-CKAR is produced in *E. coli* at high yield, is stable during long-term storage, and supports roughly a thousand reactions per liter of culture. We demonstrate functionality of the assay by measuring phospholipid-stimulated activity of full-length PKCβI and PKCβII at low-nanomolar enzyme concentrations, faithfully representing activation by second messengers. Parallel measurements with a commercial Z′-LYTE peptide assay showed similar phospholipid-dependent effects but required higher enzyme concentrations. Finally, we demonstrate that the optical signal can be reversed by λ-phosphatase and PP2A, demonstrating that the readout is phosphorylation-dependent and that the same plate format can also monitor phosphatase activity. This inexpensive, customizable assay is well suited to high-throughput screening, isozyme comparisons, mechanistic studies, and inhibitor characterization.

**Highlights:**

- Purified ExRai-CKAR reports PKC activity as a continuous change in 480/405nm excitation ratio.
- Optimized buffer conditions for running the assay such as salt, pH, BSA and temperature
- This assay can be used for phospholipid stimulated activation of PKC.
- Purified phosphorylated ExRai-CKAR can be used to determine phosphatase activity by reversal of the excitation ratio

## Introduction

Protein kinase C (PKC) is a family of serine/threonine kinases that plays fundamental roles in cellular signaling pathways. They control a diverse range of cell processes, including proliferation, differentiation, metabolism, survival, amongst other functions.^1^ PKC isozymes are archetypal multi-domain regulatory kinases, in which a conserved catalytic domain is functionally integrated with regulatory domains that respond to second messengers such as Ca^2+^ and phospholipid membranes, interact with protein binding partners, and are further controlled by phosphorylation-dependent maturation. The conventional (α, βI, βII, γ), novel (δ, ε, η, θ), and atypical (ζ, ι/λ) PKC subfamilies share common architectural features including a highly conserved C-terminal kinase domain but differ in their activation requirements and regulatory mechanisms.^2^ Thus, a robust, high-throughput kinase assay is needed to evaluate activation and activity of individual PKC isozymes.

A wide range of biochemical assays has been developed to measure kinase activity. Early studies utilized radiometric assays with [γ-^32^P] ATP to quantify phosphate transfer to protein or peptide substrates, providing high sensitivity but limited throughput and minimal mechanistic resolution, as well as requiring access to a radioisotope workspace.^3^ More recent fluorescence- and luminescence-based alternatives include labeled peptides, Förster resonance energy transfer (FRET) reporters such as CKAR, commercial FRET-peptide kits such as Z′-LYTE,^4^ PhosphoSens TTK protein kinase assays (sulfonamido-oxine-labeled peptide substrates with recombinant enzymes),^5^ antibody-based phospho-ELISA formats, and coupled ADP-detection or ATP-consumption kits have been described (Fig. 1A-B). However, many of these approaches rely on proprietary or short synthetic peptide substrates, report only endpoint activity after a development step, or are performed under conditions that exclude phospholipid-micelle activation. In addition, some formats are relatively expensive, time-consuming, complex, and/or low-throughput, and may show limited tolerance to DMSO or other additives commonly used in compound screening.

**Figure 1.**
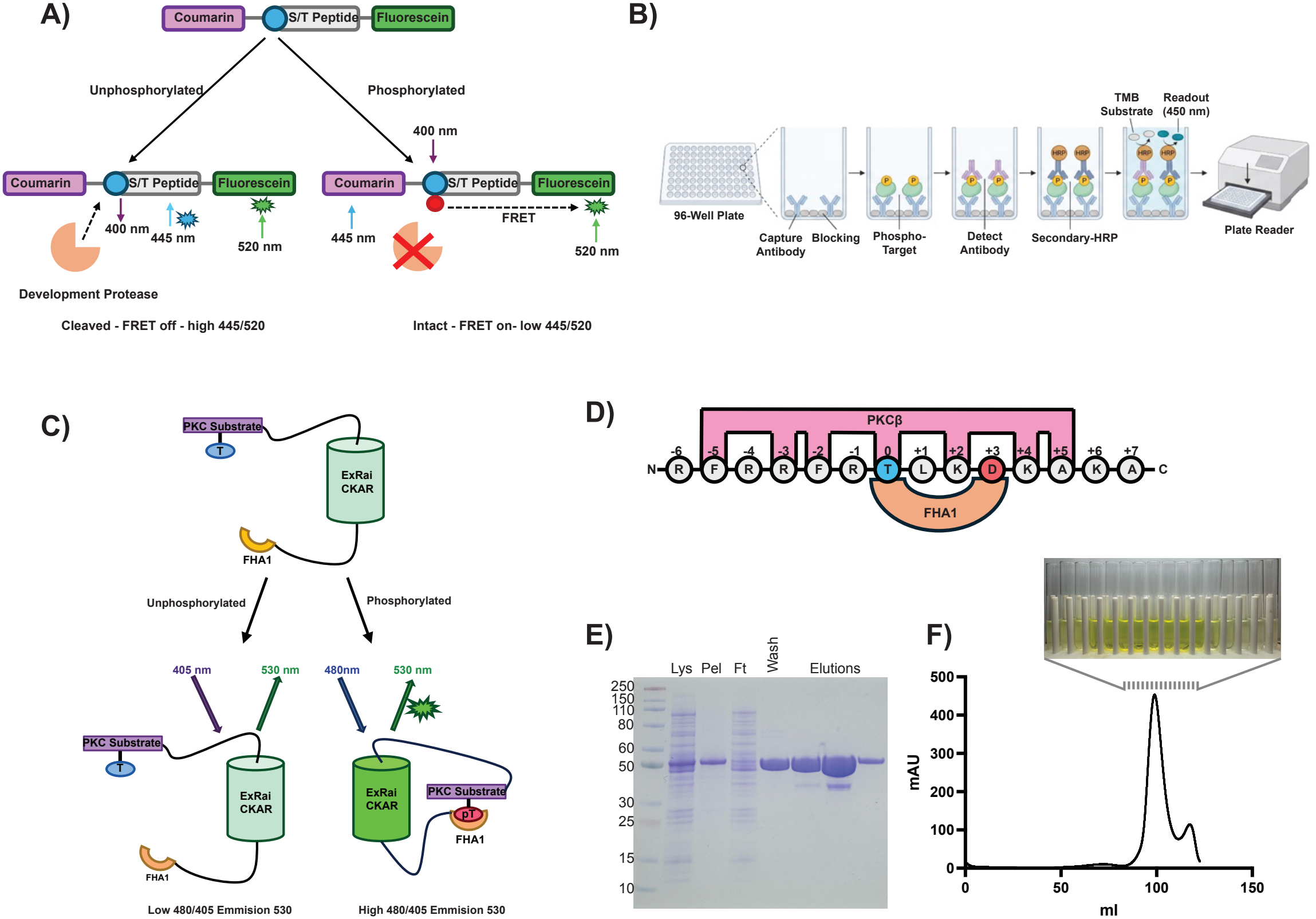
Comparison of kinase assay formats and production of recombinant ExRai-CKAR. A) Cartoon of the commercial Z′-LYTE assay, showing unphosphorylated and phosphorylated peptide substrates and subsequent development by protease cleavage. B) Cartoon of an ELISA-based plate-reader kinase assay. C) Cartoon representation of the ExRai-CKAR in vitro assay with phosphorylated and unphosphorylated states. D) ExRai-CKAR phospho-peptide substrate sequence and residues important for PKCβ and FHA1 recognition. E) SDS-PAGE of the Ni-NTA affinity chromatography of His_6_-ExRai-CKAR F) Size Exclusion Chromatogram with corresponding fractions to the major peak above

As a result, differences in assay design can strongly influence apparent activity and complicate comparisons across isoforms, mutants, or regulatory perturbations when data are generated using different assays. Accurate biochemical analysis of PKC remains challenging because catalytic activity is tightly coupled to regulatory domain engagement, cofactor binding, and membrane interactions. Subtle changes in phospholipid composition, Ca^2+^ concentration, or pseudosubstrate dynamics can significantly affect activity measurements, particularly in simplified *in vitro* formats. Therefore, a simple, robust, real-time biochemical assay that directly reports PKC activity while preserving its essential regulatory features would be of particular utility. An ideal assay would be fully customizable in terms of substrate sequence, buffer components, and activating cofactors for the kinase of interest. The assay should enable quantitative real-time kinetic analysis, be robust and simple to use, low-cost, and be readily adaptable to mutational, comparative, and mechanistic studies. Genetically encoded fluorescent reporters have a demonstrated track record of reporting PKC activity in cells using live-cell imaging. The original C-kinase activity reporter (CKAR) is a FRET sensor in which phosphorylation of a PKC substrate peptide promotes binding of an FHA1 phosphothreonine module and changes CFP–YFP FRET efficiency.^6^

However, the change in FRET ratio in response to phosphorylation is relatively small yielding a weak signal with relatively large noise and/or error in measurements.^7^ Excitation-ratiometric kinase activity reporters (ExRai-KARs) replace the FRET pair with a circularly permuted GFP fused to a substrate sequence and an FHA1 phosphopeptide binding domain.^8^ The ExRai-CKAR substrate contains a consensus PKC phosphorylation sequence (RFRRFQTLKDKAKA) that is efficiently phosphorylated by conventional and novel PKC isoforms (Fig. 1C-D). Phosphorylation-driven association of the phosphorylated peptide with the FHA1 domain shifts the conformation of the cpGFP chromophore, increasing excitation at 480 nm while decreasing excitation at ∼405 nm. The ratio of the two excitation channels (480 nm / 405 nm) measured at a constant emission wavelength of 530 nm therefore provides a single-fluorophore, concentration-independent ratiometric readout (Fig. 1C-D). The resulting ratio change using ExRai-CKAR can be several-fold, compared with the FRET emission-ratio changes of ∼20–50% for CKAR.^7,8^ The ExRai-CKAR sensor was developed for live-cell imaging but has not been evaluated as a purified biochemical sensor for real-time high-throughput *in vitro* analysis of isolated PKC isoforms.

Here, we describe a new high-throughput kinase activity assay for PKC enzymes that overcomes the limitations of current *in vitro* PKC assays by utilizing the ExRai-CKAR fluorescence reporter protein as a substrate. Recombinant ExRai-CKAR was produced in an *E. coli* expression system and key assay parameters including MgCl_2_, NaCl, pH, and BSA concentration were optimized. The assay is unaffected by DMSO concentrations of up to 1.25%, showing that it can tolerate addition of inhibitors that are dissolved in DMSO. The assay was then used to examine phospholipid-dependent activation of full-length PKCβI and PKCβII. In addition, the phosphorylated form of the reporter was generated and purified and used to show a time-dependent decrease in the 480/405 excitation ratio upon incubation with lambda protein phosphatase or PP2A, enabling the assay to report phosphatase activity as well. This approach supports robust measurement of PKC activity in a defined, yet customizable range of conditions, providing a versatile biochemical platform for investigating PKC function and regulation.

## Results

Our goal was to adapt the cell-based reporter assay into a high-throughput in vitro assay for kinase activity. To this end, we cloned the ExRai-CKAR gene into an *E. coli* expression vector containing an N-terminal His_6_ tag. This approach has previously been used for the closely related ExRai-AKAR reporter to show that changes in the excitation maximum from 405 to 480 occurred upon phosphorylation of the recombinant protein.^8^ We chose an N-terminal His_6_ tag because its small size would be expected to not interfere with the activity of the reporter, thereby simplifying purification. His_6_-ExRai-CKAR was expressed in *E. coli* and purified by immobilized-metal affinity chromatography, followed by polishing by size-exclusion chromatography on Superdex 200. This yielded >10 mg of soluble yellow-green protein per liter of culture, suitable for fluorescence measurements.

SDS-PAGE of the His_6_-ExRai-CKAR after affinity chromatography showed a highly pure (>95%) protein consisting of a band at ∼50 kDa with a minor contaminant migrating below it. Following ammonium sulfate precipitation and size-exclusion chromatography, a major peak with a trailing shoulder was observed; the yellow fluorescence of ExRai-CKAR was readily visible in the fractions corresponding to the major peak (Fig. 1E-F). The purified ExRai-CKAR was concentrated and stored at −80 °C in glycerol-containing buffer as 100 µL aliquots at 100 µM. We have observed no change in protein quality or activity after one year of storage in these conditions suggesting it is suitable for long term storage.

### Kinetic optical readout and buffer optimization

To evaluate the purified recombinant ExRai-CKAR as a real-time kinase activity reporter, we incubated 1 µM ExRai-CKAR with 1 µM full-length wild-type PKCβI in ExRai-CKAR reaction buffer. Reactions were initiated by addition of ATP after a 5-minute equilibration at 37 °C. In a 96-well plate reader, phosphorylation of ExRai-CKAR by PKCβI produced a time-dependent increase in 530 nm emission upon 480 nm excitation and a reciprocal decrease upon 405 nm excitation over 30 min (Fig. 2A). Kinase activity was therefore quantified as the change in the 480/405 excitation ratio versus time. The ratio changed linearly over the 30-minute measurement period, indicating a constant rate of phosphorylation.. We observed a >2-fold change in the 480/405 excitation ratio, which yield a strong signal and minimizes measurement error.

**Figure 2.**
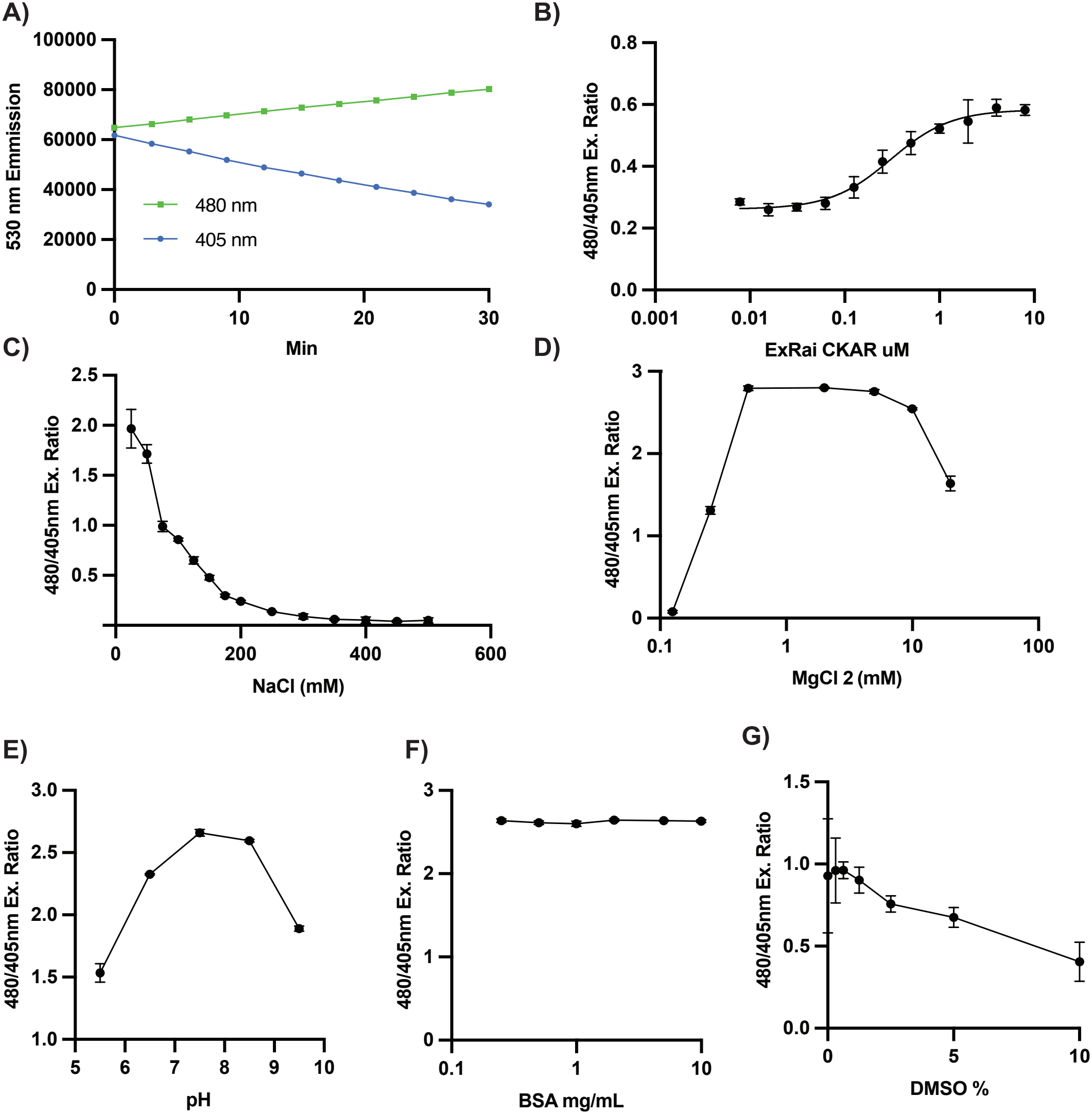
Kinetic readout and buffer optimization of the ExRai-CKAR assay. A) Time course excitation at 405 nm and 480 nm and emission at 530 nm. B) ExRai-CKAR sensor concentration optimization C) Assay optimization for NaCl concentration D) Assay optimization for MgCl_2_ concentration E) Assay optimization for pH F) Assay optimization for BSA G) Assay optimization for DMSO toleration All data shown has n=3 replicates and Data are mean ± SD

After establishing the assay measurement parameters, we varied the concentration of ExRai-CKAR reporter in the assay so we could find the optimal concentration that maximizes signal amplitude and assay performance while minimizing protein consumption. A range of reporter concentrations showed that the 30-minute excitation-ratio change increased with ExRai-CKAR concentration and approached a plateau around 1 µM, beyond which there was no further change in rate (Fig. 2B). We therefore adopted 1 µM reporter as the working concentration, balancing signal amplitude against protein consumption.

We next examined the assay buffer conditions, including NaCl, MgCl_2_, pH, and BSA concentrations, as well as its tolerance to DMSO. NaCl concentration had a significant effect on the reporter signal: the ratio change declined steeply as NaCl increased above 50 mM, but the measurable signal remained up to around 150 mM and was essentially abolished above ∼300 mM (Fig. 2C). Magnesium was stimulatory at low millimolar concentrations, plateauing at 0.5–5 mM MgCl_2_, with reduced activity at 10–20 mM (Fig. 2D), consistent with the requirement for Mg^2+^ and spanning the physiological Mg^2+^ concentration found in cells.^9,10^ The assay was active across the entire pH range tested (5.5–9.5), with a maximum at 7.5–8.5 (Fig. 2E). BSA is often added to prevent nonspecific interactions with hydrophobic surfaces on the assay vessel. The reaction rate was unaffected by addition of up to 10 mg/mL BSA (Fig. 2F). As DMSO is common solvent for inhibitor compounds, we evaluated the effect of inclusion of DMSO. The ExRai-CKAR assay showed no signal reduction in activity at DMSO concentrations up to 1.25%, with only a modest decrease in activity by about half at 10% DMSO (Fig. 2G), indicating that DMSO is well-tolerated in this assay. A constant 2 mM DTT was included as the reducing agent throughout these experiments to prevent oxidation. From these data, we defined an optimal working buffer of 20 mM HEPES (pH 7.5), 5 mM MgCl_2_, low ionic strength (≤50 mM NaCl), and 1 mg mL^−1^ BSA.

### PKCβ1 vs β2 phospholipid stimulation and temperature dependence comparisons

Conventional PKC isozymes, including PKCβI and PKCβII, are activated by phosphatidylserine (PS)- and diacylglycerol (DAG)-containing micelles in the presence of Ca^2+^.^11^ To determine whether the ExRai-CKAR kinase assay can be used to detect phospholipid-dependent stimulation of closely related PKC isoforms, we compared phosphorylation by both PKCβ isoforms in the presence and absence of micelles containing PS, DAG< and Triton-X-100.^7^ We observed increase activity for both isoforms upon the inclusion of phospholipid micelles. The micelles decreased the pEC_50_ of PKCβI 3.6-fold and that of PKCβII 5.3-fold (Table 1), such that comparable 30-minute ratio changes were achieved with reduced enzyme input when phospholipids were present (Fig. 3A-B).

| **ExRai-CKAR pEC<sub>50</sub> (nM)** | - Phospholipids | + Phospholipids |
|---|---|---|
| PKCβI FL WT | 24.2 ± 1.1 | 6.67 ± 0.06 |
| PKCβI CAT | 0.138 ± 0.003 | 0.140 ± 0.004 |
| PKCβII FL WT | 27.1 ± 2.7 | 5.1 ± 0.4 |
| PKCβI CAT | 0.172 ± 0.005 | 0.25 ± 0.02 |
| **Z-Lyte pEC<sub>50</sub> (nM)** | - Phospholipids | + Phospholipids |
| PKCβI FL WT | 101 ± 7 | 15.1 ± 1.7 |
| PKCβII FL WT | 54 ± 4 | 13 ± 2 |

**Figure 3.**
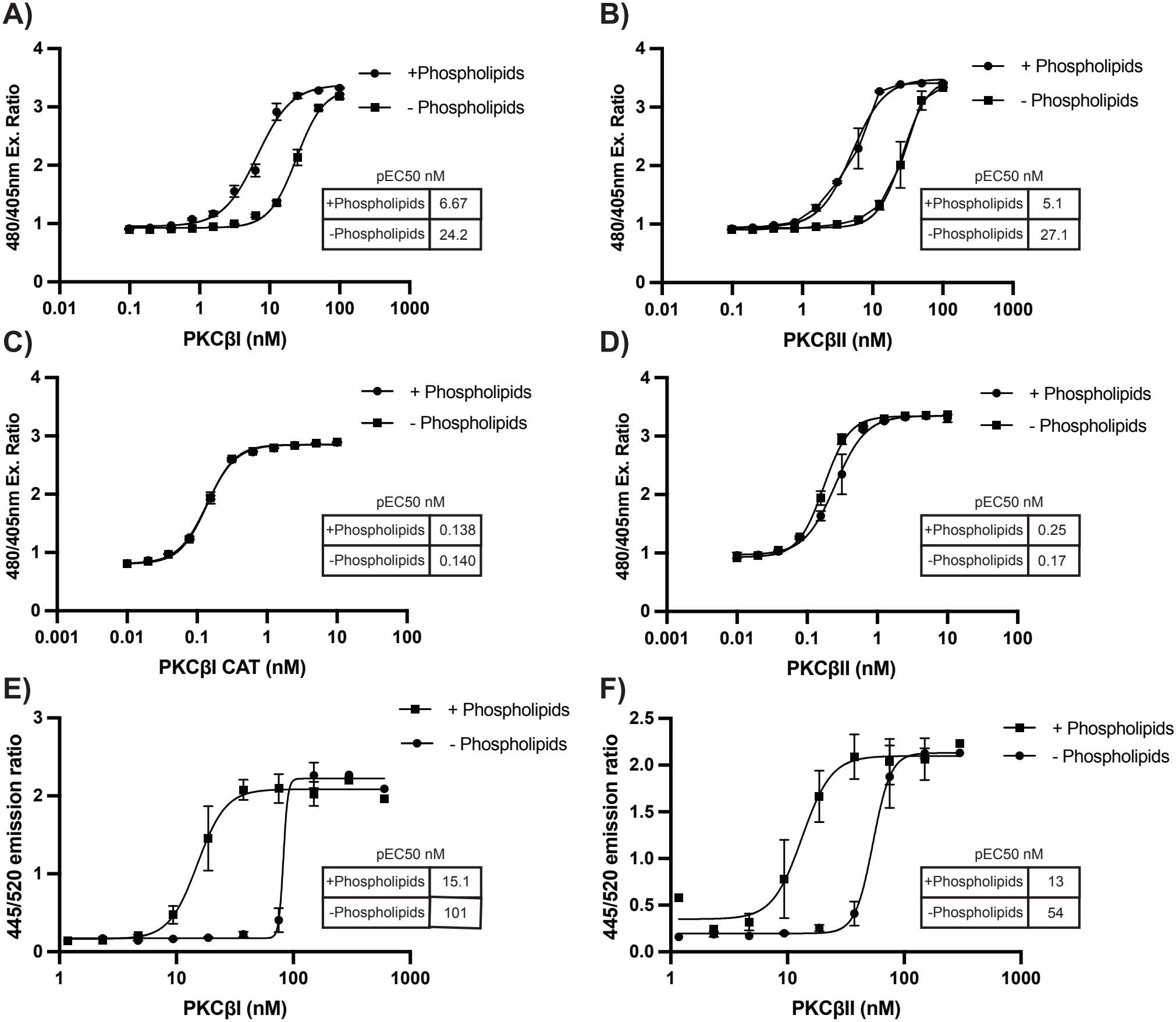
phospholipid-dependent activity of full-length PKCβ isoforms and isolated kinase domains. A) Baseline kinase activity of full-length wild-type PKCβI measured with the ExRai-CKAR assay. B) Baseline kinase activity of full-length wild-type PKCβII measured with the ExRai-CKAR assay. C) Baseline kinase activity of the PKCβI kinase domain measured with the ExRai-CKAR assay. D) Baseline kinase activity of the PKCβII kinase domain measured with the ExRai-CKAR assay. E) Baseline kinase activity of full-length wild-type PKCβI measured with the Z′-LYTE assay. F) Baseline kinase activity of full-length wild-type PKCβII measured with the Z′-LYTE assay. All data shown has n=3 replicates and Data are mean ± SD

To demonstrate that the observed lipid stimulation of full-length PKCβ reflects regulatory-domain-dependent activation rather than a nonspecific effect on the kinase core, we purified and tested the isolated kinase domains of both PKCβI and PKCβII. Both kinase domains exhibited substantially higher catalytic activity than the corresponding full-length proteins, with pEC50 values of 0.14 nM for the PKCβI kinase domain and 0.17and 0.25 nM for the PKCβII kinase domain (Fig 3A-D). These results demonstrate that the isolated kinase domains are constitutively active and lipid-insensitive, as expected for free catalytic cores. In contrast, the full-length enzymes required phospholipid micelles for efficient activity, demonstrating that the ExRai-CKAR assay reports lipid-dependent activation by conventional PKC isozymes rather than activity arising from constitutively active, lipid-insensitive fragments. Collectively, this demonstrates that ExRai-CKAR is suitable for assaying full-length PKC phospholipid-stimulated activation.

### ExRai CKAR vs. Z-lyte

To compare ExRai-CKAR performance with a commercially available and established *in vitro* kinase activity assay, we assayed the same PKCβI and PKCβII proteins in a Z′-LYTE Ser/Thr 7 peptide assay^4^ (a commercial peptide substrate of undisclosed sequence), with or without the same class of PS/DAG/Triton phospholipid micelles (Fig. 3E-F). Activity was recorded as the 445/520 emission ratio after protease development of the reporter. Phospholipids increased kinase activity to a similar extent as observed with ExRai-CKAR: the pEC_50_ for PKCβI decreased 6.7–fold with phospholipids, and the pEC_50_ for PKCβII decreased 4.1-fold (Table 1).

Endpoint peptide phosphorylation can detect PKC activity and phospholipid-dependent activation of PKCβI/II. These results also indicate a preference of PKCβ for the ExRai-CKAR sensor peptide relative to the commercial Z′-LYTE peptide, as higher enzyme concentrations were required to achieve comparable activity with the Z′-LYTE substrate under otherwise matched conditions.

### The ExRai-CKAR signal is reversed by protein phosphatases

Given that phosphorylation increases the 480/405 excitation ratio, we hypothesized that the fluorescence change would be reversible by a phosphatase and furthermore could be used as a reporter to measure phosphatase activity on substrates that had been phosphorylated by PKC. To test this, we incubated ExRai-CKAR with PKCβI and ATP under conditions sufficient to fully phosphorylate the substrate, then removed the kinase by size-exclusion chromatography to generate the p-ExRai-CKAR reporter. Although some residual PKCβI enzyme could remain, ATP will be completely removed preventing any re-phosphorylation during subsequent assay steps. Incubation of the p-ExRai-CKAR phospho-reporter with lambda protein phosphatase produced a rapid decrease in the 480/405 excitation ratio. PP2A with inclusion of Mn^2+^ cofactor decreased the ratio more slowly than lambda phosphatase, with PP2A and Mg^2+^ yielding an even slower rate. whereas a negative control rection lacking phosphatase remained high (Fig. 4).

**Figure 4.**
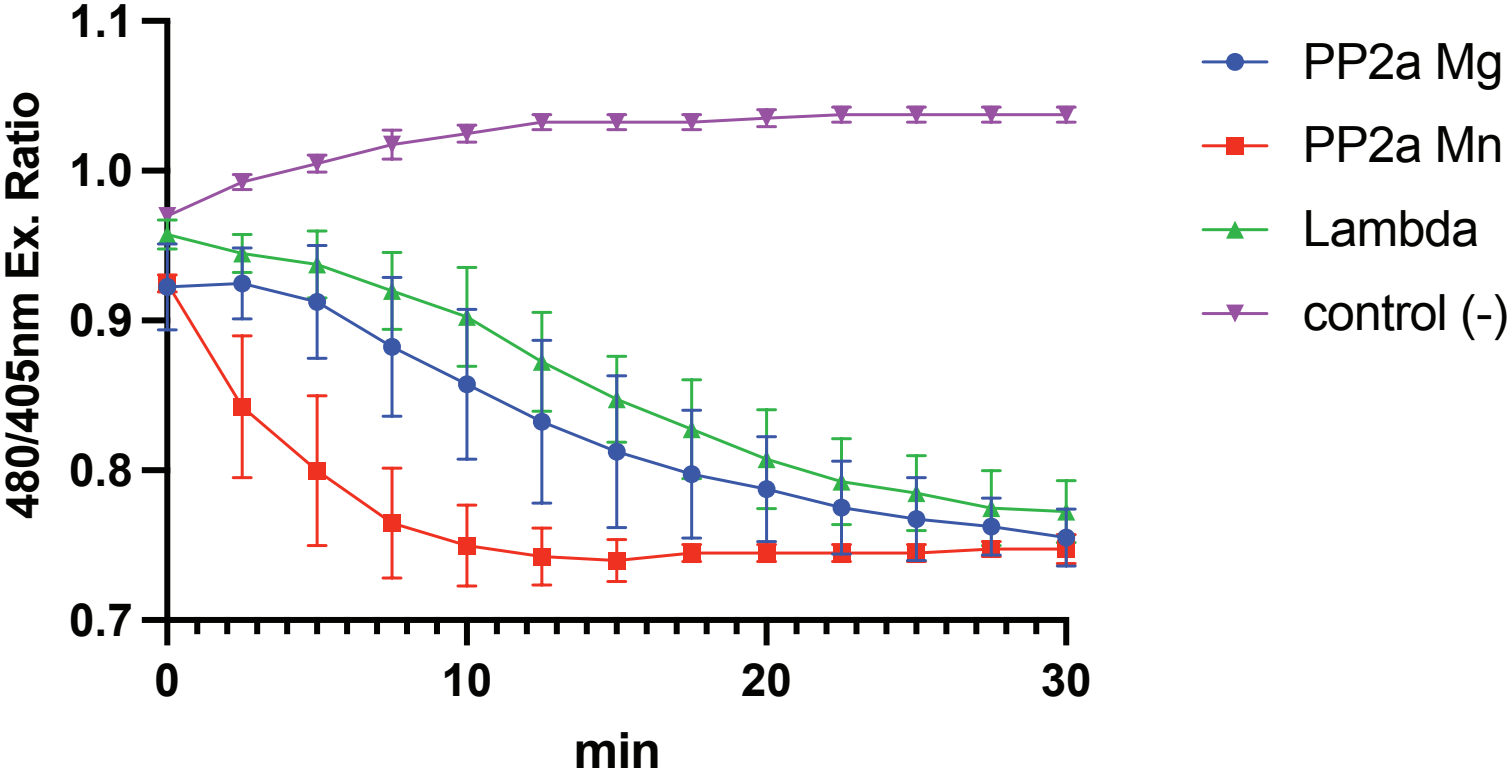
Reversal of the ExRai-CKAR signal by protein phosphatases. A) Time course of dephosphorylation of phospho-ExRai-CKAR by PP2A (in the presence of Mg^2+^ or Mn^2+^) and by lambda protein phosphatase. The no-phosphatase control (purple) retains the elevated 530 nm emission signal.

These results demonstrate that the fluorescence change is both chemically reversible and tracks the phosphorylation state of the reporter. They also show that p-ExRai-CKAR can be used to measure phosphatase activity in an accurate, real-time, high-throughput assay format, expanding its utility to include real-time in vitro phosphatase measurements.

## Discussion

PKC catalytic activity is regulated by multiple mechanisms. Phospholipid composition, Ca^2+^, ionic strength, and pseudosubstrate occupancy change the fraction of enzyme that is catalytically active. Structures of full-length PKCβI and PKCβII show that PS/DAG engagement acts as a lipid lever to yield a conformational change that drives the autoinhibited conformation into an ordered active state.^7^ An *in vitro* assay for PKC is therefore the most useful if it can incorporate the activators of that transition rather than only evaluate the activity of a deregulated catalytic fragment. Previous kinase assays rely on proprietary or short synthetic peptide substrates that lack the structural context of physiological protein targets, detect only endpoint activity after a required development step, or are run under conditions that exclude phospholipid-micelle activation. The ExRai-CKAR substrate addresses these limitations by enabling continuous, real-time measurements of PKC activity under conditions that are customizable and can include phospholipid engagement and cofactor binding. Using ExRai-CKAR, both PKCβ splice variants remain phospholipid-gated after isolation, and PS/DAG micelles left-shift the enzyme concentration-response by 3.6 and 5.3-fold respectively, whereas PS/DAG micelles showed no stimulation of their isolated kinase domains showed (Fig. 3 and Table 1). Comparing phospholipid-stimulated full-length enzymes with their uninhibited kinase domains revealed a 47.6-fold higher apparent activity for PKCβI and an 20.4-fold higher apparent activity for PKCβII (Fig. 3 and Table 1). Although phospholipid stimulation clearly increases the activity of the full-length proteins, the isolated kinase domains remain more active, indicating that current micelle conditions do not fully relieve autoinhibition. Because the assay reports both states, it provides a practical way to screen and optimize phospholipid micelles (or other cofactors) to drive full-length PKC closer to the activity of the uninhibited kinase domain. Because the reporter is a folded PKC-site protein rather than a short peptide or an ADP-detection couple, the optical change tracks the regulated enzyme more closely than endpoint peptide kits. In that limited but important sense, ExRai-CKAR is among the more faithful biochemical readouts of conventional PKC activity currently available.

The format is also economical at the scale needed define the differences between different isoforms and mutants. One liter of bacterial culture yields enough purified ExRai-CKAR for approximately 1,250 standard 100 µL reactions at the working concentration of 1 µM, and the purified reporter retains activity after one year of storage at −80 °C. The single-fluorophore 480/405 excitation ratio is concentration-independent and insensitive to small differences in concentration that would be due to well-to-well variation that limits intensity-only plate assays. Continuous kinetic sampling further supplies both an initial slope and a 30-minute endpoint from the same wells. The assay also tolerates 1.25% DMSO with no change in signal, and maintains significant even up to 10% DMSO, supporting its use in high-throughput screening of compound libraries dissolved in DMSO. Side-by-side enzyme titrations with the Z′-LYTE assay illustrate why substrate choice matters. The commercial FRET peptide still detects activity and PKC activation by phospholipids, but under matched enzyme and micelle conditions it requires higher enzyme concentrations, shows a larger pEC_50_, and exhibits more variability amongst replicates than ExRai-CKAR. This difference makes ExRai-CKAR particularly useful for comparing closely related isoforms or mutants whose regulatory properties differ only modestly, including at the low-nanomolar enzyme concentrations used here.

A distinguishing feature of ExRai-CKAR is the tunability of its phosphoacceptor peptide. In principle, the phosphoacceptor peptide of ExRai-CKAR can be replaced with any sequence can be phosphorylated by a kinase of interest and recognized by FHA1 by engineering mutations in the ExRai-CKAR expression plasmid. For example, this would support mutational studies that examine the effects of single amino acid substitutions within the substrate motif or known substrates of a PKC isozyme. The only requirement is that the phosphoacceptor sequence contain a threonine at the phosphoacceptor site and an aspartate residue at position +3 (Fig. 1C).^12,13^ Once an expression plasmid is generated, the same bacterial expression and purification pipeline can would be capable of producing a modified ExRai-CKAR reporter substrate that performs similarly in kinase assays. We have also shown that the same ExRai-CKAR sensor can also be utilized in a phosphatase assay. After phosphorylation and FPLC purification, p-ExRai-CKAR is a substrate that allows continuous real-time readout for phosphatases such as lambda phosphatase and PP2A. Reduction of the 480/405 ratio after kinase removal also shows that the optical change that was observed in kinase assays is phosphorylation-dependent rather than an artifact of, for example, ATP, phospholipids, or photobleaching. PP2A dephosphorylates the reporter more slowly than lambda phosphatase and is faster in the presence of Mn^2+^ than Mg^2+^, consistent with the known metal preference of PP2A.^14^ These results indicate that the same plate format can resolve phosphatase kinetics, not merely the presence or absence of activity, and expand the utility of the reporter beyond kinase assays.

This assay delivers clear practical and scientific advantages. It is high-throughput, low-cost, and supported by a stable bacterial expression pipeline that yields thousands of reactions per liter of bacterial expression media. The known substrate sequence makes the reporter modular and adaptable to other kinases, while the single-fluorophore 480/405 ratio reduces well-to-well variability and the phosphorylation-dependent signal is chemically reversible. Together, these features establish ExRai-CKAR as a customizable, cofactor-sensitive platform for quantitative comparison of PKC isoform activity, regulatory mechanisms, and phosphatase function.

## Materials and Methods

### Cloning of ExRai-CKAR

The coding sequence of ExRai-CKAR was amplified from pcDNA3-ExRai-CKAR (Addgene #118409) into pDest-527 (Addgene #11518), which contains a T7-driven, N-terminal His_6_-tag for bacterial expression. Amplification used ligation independent cloning followed by LR cloning. ExRai-CKAR-F-agcattggattggaagtatgcGATCCCATGCGATTCAGAAGA. ExRai-CKAR-R-ttatccacttccaatgtagTTAGCGATCAACTTTGTTCTGCTC. Lowercase bases are LIC adapters and uppercase bases anneal to the insert. The PCR product was inserted into pMCentr2 by LIC and then recombined into pDest-527 by LR clonase reaction. The resulting plasmid expresses His_6_–ExRai-CKAR in E. coli.

### Expression and purification of ExRai-CKAR

E. coli cells harboring the ExRai-CKAR expression plasmid were grown in 2 L of Terrific Broth (Research Products International) supplemented with 300 µL Antifoam 204 (Sigma-Aldrich) in a LEX-48 bioreactor (Epiphyte3) at 37 °C until OD_600_ reached 3.0–4.0. Expression was induced with 50 µM isopropyl-β-D-thiogalactopyranoside (IPTG; Goldbio) for 18 h at 16 °C. Cells were harvested at 6,000 × g for 20 min at 4 °C and stored at −80 °C.

Pellets were thawed and resuspended in Ni running buffer (20 mM Tris-HCl pH 7.5, 300 mM NaCl, 0.5 mM TCEP, 10 mM imidazole) supplemented with 0.1 mg mL^−1^ lysozyme and a 1:2,000 dilution of ethanol-saturated phenylmethylsulfonyl fluoride (PMSF; Goldbio), then incubated on ice for 30 min. Lysate was sonicated at 80% power for three 30-second bursts with a Branson 250 sonifier and clarified at 25,000 × g for 30 min. The soluble fraction was loaded onto Ni-NTA resin (Qiagen) pre-equilibrated in the same buffer, washed with six column volumes of lysis buffer, and eluted with Ni running buffer containing 250 mM imidazole. Protein was precipitated with two volumes of 4 M ammonium sulfate, collected at 25,000 × g for 30 min, redissolved in 2 mL of 20 mM Tris-HCl pH 7.5, 0.5 mM TCEP and polished on a Superdex 200 16/60 column (Cytiva) in 20 mM Tris-HCl pH 7.5, 300 mM NaCl, 0.5 mM TCEP. Peak fractions were pooled, concentrated, and stored at −80 °C in 20 mM Tris-HCl pH 7.5, 0.5 mM TCEP and 25% glycerol.

### Expression and purification of full-length PKCβI and PKCβII

Full-length human PKCβI and PKCβII were expressed as YFP fusions in suspension HEK293F cells, captured on GFP-enhancer nanobody resin, cleaved with TEV or PreScission protease (kinase domain isolation), and polished by anion-exchange and Superdex 200 chromatography as described previously.^7^ Typical yield of the 77 kDa enzymes was 3–6 mg L^−1^ of culture. Proteins were stored at −80 °C in 20 mM Tris-HCl pH 8.0, 100 mM NaCl, 1 mM MgCl_2_, 0.5 mM TCEP, 25% (v/v) glycerol.

### Preparation of PS/DAG/Triton lipid micelles

Lipid micelles were prepared fresh from PS, DAG (DOG), and Triton X-100. For 1 mL of 10× phospholipid stock, 20 µL of 10 mg/mL PS and 8 µL of 1 mg/mL DAG were combined in a microcentrifuge tube. Chloroform was evaporated under a stream of dry air or on a low-heat evaporator until a thin film remained. The film was reconstituted with 250 µL of 0.04% Triton X-100 and 750 µL of Milli-Q water (nominal PS:DAG:Triton ratio 72:3:25 by the laboratory protocol). The suspension was vortexed for 30 s and sonicated twice for 10 seconds at 10% power with a Branson 250 microtip, cooling the tube between bursts and keeping the tip near the base of the liquid to limit foaming. The 10× stock was diluted with Milli-Q water to a 4× working solution immediately before use.

### ExRai-CKAR in vitro kinase assay

4× kinase buffer contained 80 mM HEPES pH 7.5, 20 mM MgCl_2_, 8 mM DTT, and 2 mM CaCl_2_. PKC dilution buffer contained 20 mM Tris-HCl pH 8.0, 100 mM NaCl, 2 mM MgCl_2_, 25% (v/v) glycerol. Purified PKC was diluted to a 8× stock in dilution buffer. Serial 1:1 dilutions were prepared in the same buffer with the addition of 1 mg/mL BSA, always including a no-enzyme well. ExRai-CKAR was diluted to 8 µM in dilution buffer.

Each 100 µL reaction in a 96-well plate contained 25 µL 4× kinase buffer, 25 µL Milli-Q water or 4× phospholipid (or 4× compound vehicle), 12.5 µL of 8× PKC, 12.5 µL of 8 µM ExRai-CKAR, and 25 µL of 400 µM ATP added last. These volumes give nominal final concentrations of 20 mM HEPES pH 7.5, 5 mM MgCl_2_, 2 mM DTT, 1 mg/mL BSA, 0.6 mM CaCl_2_, 1 µM ExRai-CKAR, and 100 µM ATP, plus the indicated PKC and compound. Components except ATP were mixed with a multichannel pipette, avoiding bubbles, and the plate was pre-incubated at 37 °C for at least 5 min. ATP was then added to start the reaction, and the plate was read immediately.

Measurements were collected on a CLARIOstar Plus plate reader (BMG Labtech) at 37 °C. Emission at 530/20 nm was recorded with 405/15 nm and 480/15 nm excitation every 3 min for 60 min. No-enzyme wells were used to correct fluorophore decay. The excitation ratio F_480_/F_405_ was calculated in MARS (BMG Labtech). Activity was expressed as the change in excitation ratio versus time, or as the ratio at a fixed 30 min time point) and analyzed in GraphPad Prism 11.

### Z′-LYTE assay

Kinase activity was measured with the Z′-LYTE Kinase Assay Kit – Ser/Thr 7 Peptide (Thermo Fisher) according to the manufacturer’s protocol. Reactions contained kit kinase buffer (nominal 1× composition 50 mM HEPES pH 7.5, 10 mM MgCl_2_, 1 mM EGTA, 0.01% Brij-35 after dilution of the supplied 5× stock), 40 µg mL^−1^ PS/DAG phospholipids or an equal volume of Milli-Q water, PKC at the indicated concentration, compound where used, 40 µM ATP, and 2 µM Ser/Thr 7 peptide. Peptide/ATP was added last to start the reaction. After 1 h at room temperature, development reagent was added as specified by the manufacturer and the plate was read on the CLARIOstar Plus. Fractional phosphorylation was calculated from the ratio of coumarin emission at 445 nm to fluorescein emission at 520 nm after a 1-hour development incubation.

### Dephosphorylation of phospho-ExRai-CKAR

ExRai-CKAR (10 µM) was phosphorylated for 1 h at 37 °C with 1 µM PKCβI and 100 µM ATP in 20 mM Tris-HCl pH 8.0, 100 mM NaCl, 2 mM MgCl_2_, 1 mM TCEP, and 25% (v/v) glycerol. PKCβI was removed by size exclusion chromatography using a Superdex 200 Increase. Dephosphorylation reactions contained 1 µM phospho-ExRai-CKAR and a two-fold dilution series of lambda protein phosphatase, or PP2A in 20 mM Tris-HCl pH 7.5, 300 mM NaCl, 0.5 mM TCEP, 1 mg mL^−1^ BSA, and either 2 mM MgCl_2_ or 2 mM MnCl_2_ as appropriate for the phosphatase. The 480/405 excitation ratio was recorded every 5 min for 1 h at 37 °C with the same filter set used for the kinase assay. A no-phosphatase control monitored spontaneous fluorescence drift. Ratios were calculated in MARS and plotted in Prism 10.

### Statistics and reproducibility

All experiments were independently repeated as noted in the figure legends. Statistical analysis was performed using GraphPad Prism 11.

## Acknowledgements

This work was supported by NIH grants KUH Generator TL1DK147565, the Mayo Clinic Breast Cancer SPORE P50CA116201 and the Mayo Clinic Summer Undergrad Research Fellowship. Figure 1b was created in BioRender. Wyatt, S. (2026) https://BioRender.com/unci6pb.

## References

1. Li, Y. et al. Protein kinase C family: structures, biological functions, diseases, and pharmaceutical interventions. MedComm 6, e70474 (2025).

2. Newton, A. C. Protein kinase C: perfectly balanced. Crit. Rev. Biochem. Mol. Biol. 53, 208–230 (2018).

3. Hastie, C. J., McLauchlan, H. J. & Cohen, P. Assay of protein kinases using radiolabeled ATP: a protocol. Nat. Protoc. 1, 968–971 (2006).

4. Rodems, S. M. et al. A FRET-based assay platform for ultra-high density drug screening of protein kinases and phosphatases. Assay Drug Dev. Technol. 1, 9–19 (2002).

5. Shults, M. D. & Imperiali, B. Versatile fluorescence probes of protein kinase activity. J. Am. Chem. Soc. 125, 14248–14249 (2003).

6. Violin, J. D., Zhang, J., Tsien, R. Y. & Newton, A. C. A genetically encoded fluorescent reporter reveals oscillatory phosphorylation by protein kinase C. J. Cell Biol. 161, 899–909 (2003).

7. Cong, A. T. Q. et al. Molecular basis of allosteric regulation and pharmaceutical targeting of protein kinase Cβ. Nat. Commun. 17, 6703 (2026).

8. Mehta, S. et al. Single-fluorophore biosensors for sensitive and multiplexed detection of signalling activities. Nat. Cell Biol. 20, 1215–1225 (2018).

9. Tashiro, M., Inoue, H. & Konishi, M. Modulation of Mg2+ influx and cytoplasmic free Mg2+ concentration in rat ventricular myocytes. J. Physiol. Sci. 69, 97–102 (2019).

10. Romani, A. M. P. Cellular magnesium homeostasis. Arch. Biochem. Biophys. 512, 1–23 (2011).

11. Newton, A. C. Protein kinase C: structure, function, and regulation. J. Biol. Chem. 270, 28495–28498 (1995).

12. Durocher, D. et al. The molecular basis of FHA domain:phosphopeptide binding specificity and implications for phospho-dependent signaling mechanisms. Mol. Cell 6, 1169–1182 (2000).

13. Yongkiettrakul, S., Byeon, I.-J. L. & Tsai, M.-D. The ligand specificity of yeast Rad53 FHA domains at the +3 position is determined by nonconserved residues. Biochemistry 43, 3862–3869 (2004).

14. Cai, L., Chu, Y., Wilson, S. E. & Schlender, K. K. A metal-dependent form of protein phosphatase 2A. Biochem. Biophys. Res. Commun. 208, 274–279 (1995).

